# Prioritising space and actions for Freshwater Mussels and host Fishes: protection and restoration planning in Southern Portugal

**DOI:** 10.64898/2026.12.16.774566

**Authors:** Tamara Spielberger, Manuel Lopes-Lima, Ronaldo Sousa, Janine P. Da Silva, Rafael Miranda, Nelson Fernandes, Joana Garrido Nogueira

## Abstract

Conservation plans for freshwater mussels (Unionida) usually ask where to protect, yet in degraded rivers few areas remain free of threats, and mussels depend on host fishes that are themselves affected by fragmentation among other factors. We tested whether multi-action systematic conservation planning, which allocates protection and threat-specific restoration jointly, can deliver cost-efficient and connected strategies for mussel–host systems, using four native mussels and ten host fishes in the Mediterranean Sado, Mira and Guadiana catchments of southern Portugal as a case study. Species distribution models were combined with four threats (river barriers, cropland, human population density and climate-driven habitat loss) across sub-basins, with targets weighted by extinction risk and connectivity penalties applied globally and within each action. Restoration dominated the optimal plan, and barrier mitigation, which can restore both habitat and host-fish movement, was the most frequent action. Barrier mitigation, however, reflects the ubiquity of mapped barriers rather than an assessment of individual structures, whose role as drought refuges or invasion barriers must be evaluated before any intervention. Restoration targets were met for every species, but protection targets were unattainable for most because few sub-basins were free of threats, and priority areas for protection lay largely outside the Natura 2000 network. In degraded Mediterranean rivers, mussel conservation therefore requires protection and threat abatement to be planned together, with mussels and their hosts treated as a single conservation unit.

## 1. Introduction

Planning for freshwater conservation is more urgent than ever, as about one quarter of freshwater animal species are now threatened with extinction (Sayer et al., 2025). Freshwater mussels (Bivalvia: Unionida) are among the most affected groups: around 40% of assessed species are Near Threatened, threatened or extinct (Lopes-Lima et al., 2018; Böhm et al., 2021; IUCN, 2026), and European populations are declining across their ranges (Lopes-Lima et al., 2017; Sousa et al., 2023; Zając et al., 2026). Mediterranean rivers accumulate threats related to water scarcity, flow intermittency and recurrent droughts, combined with damming, agricultural intensification, biological invasions and pollution (Filipe et al., 2013; Benson et al., 2021), which together have caused recurrent mass mortality events (Sousa et al., 2012; Nogueira et al., 2021b; Cushway et al., 2025). In Portugal, mussel abundance fell by about two-thirds over two decades, and only 40% of formerly occupied sites still hold populations (Lopes-Lima et al., 2023).

Mussel persistence depends not only on habitat but also on an obligate interaction with specific fish species. Unionid larvae (glochidia) are parasites that must attach to a compatible fish to metamorphose, and fish movement provides most of the mussels’ dispersal capacity (Modesto et al., 2018). A mussel can therefore persist only where its own environmental requirements are met and compatible host fishes are present. As a result, range projections under climate change differ markedly when host distributions are taken into account (Da Silva et al., 2022, 2023). This is a freshwater example of a broader problem: biotic interactions shape species distributions but are rarely represented in conservation planning (Wisz et al., 2013; Nogueira et al., 2023; Da Silva et al. 2024; Galiana & Araújo, 2026). Conservation units for mussels should thus be mussel–host systems, not mussels alone.

Policy now demands spatial planning at the scale of these declines. Targets 2 and 3 of the Kunming-Montreal Global Biodiversity Framework (GBF) commit parties to place 30% of degraded ecosystems under effective restoration and to conserve 30% of land and inland waters by 2030 (CBD, 2022). In line with this, the EU Nature Restoration Regulation sets a target of restoring at least 25,000 km of free-flowing rivers, mainly through barrier removal (Regulation (EU) 2024/1991, 2024). Systematic conservation planning (SCP) offers a transparent way to meet such targets efficiently, by selecting complementary sets of planning units that represent biodiversity features at minimum cost (Margules & Pressey, 2000; Kukkala & Moilanen, 2013). In recent years, SCP has moved from reserve selection towards the prioritisation of actions, with multi-action formulations that allocate distinct threat-specific actions to different places (Cattarino et al., 2015; Salgado-Rojas et al., 2020, 2025). Exact integer-programming solvers now guarantee optimal solutions (Beyer et al., 2016; Schuster et al., 2020), and climate-smart and uncertainty-aware approaches are emerging (Giakoumi et al., 2025).

Yet these advances have been slow to reach freshwater planning, where directional connectivity and sparse, outdated biodiversity data violate many of the assumptions built into standard approaches. River networks are hierarchical and directional, so threats and organisms propagate upstream and downstream, and adequate plans tend to require large fractions of catchments (Linke et al., 2011; Hermoso et al., 2011a, 2015b). Protected areas in the Iberian Peninsula, mostly designated for terrestrial species, represent freshwater biodiversity poorly (Hermoso et al., 2015a; Nogueira et al., 2021a,c), and restoration of degraded habitat is considered indispensable for Mediterranean mussels (Da Silva et al., 2023; Lopes-Lima et al., 2023). However, mussel conservation has mostly been planned reach by reach, and restoration toolboxes are rarely embedded in catchment-scale prioritisation (Eveleens & Febria, 2022; Sousa et al., 2023). Without restoring habitats first, their protection could remain only on paper and even risk the waste of resources. Most SCP outputs also ignore the social and political conditions that determine whether plans are implemented, which limits their uptake (Knight et al., 2008; Araújo, 2025).

Here we develop a multi-action conservation and restoration plan for four native freshwater mussels and ten host fishes in the Sado, Mira and Guadiana catchments. We used *prioriactions* (Salgado-Rojas et al., 2025) to allocate protection and four threat-specific restoration actions across sub-basins, while penalising longitudinal fragmentation. Previous prioritisations for Iberian mussel–host systems identified priority areas for conservation (Nogueira et al., 2023; Da Silva et al., 2024). Here, we take a step further and determine which threat-specific action is needed where, with explicit and paired protection and restoration targets. We tested three expectations: (i) because Mediterranean catchments are pervasively threatened, threat-free units would be too few to meet protection targets, and a cost-efficient plan would rely more on restoration than on protection; (ii) priority areas for mussel–host systems would overlap little with the existing protected area network; and (iii) action-specific connectivity penalties would produce spatially coherent blocks of actions at modest additional cost. We present the results as a screening tool rather than a prescriptive plan, identifying where protection and threat abatement are most needed to meet current policy targets.

## 2. Materials and methods

### 2.1 Study area and planning units

The study area covers 22,705 km² of southern Portugal and comprises the Sado and Mira River Basin District (RH6) and the Portuguese part of the Guadiana River Basin District (RH7) (Fig. 1). The climate is Mediterranean, with hot, dry summers, low and irregular precipitation, and recurrent water scarcity (Sabater et al., 2022). The study area was divided into 180 planning units (PUs), corresponding to the HydroBASINS level 12 sub-basins within the region (0.3– 2,846.8 km²), derived from the HydroSHEDS river network (Lehner & Grill, 2013). Sub-basins are the recommended units for freshwater SCP because they align management with hydrological processes and make freshwater planning more tractable (Linke et al., 2007).

**Figure 1.**
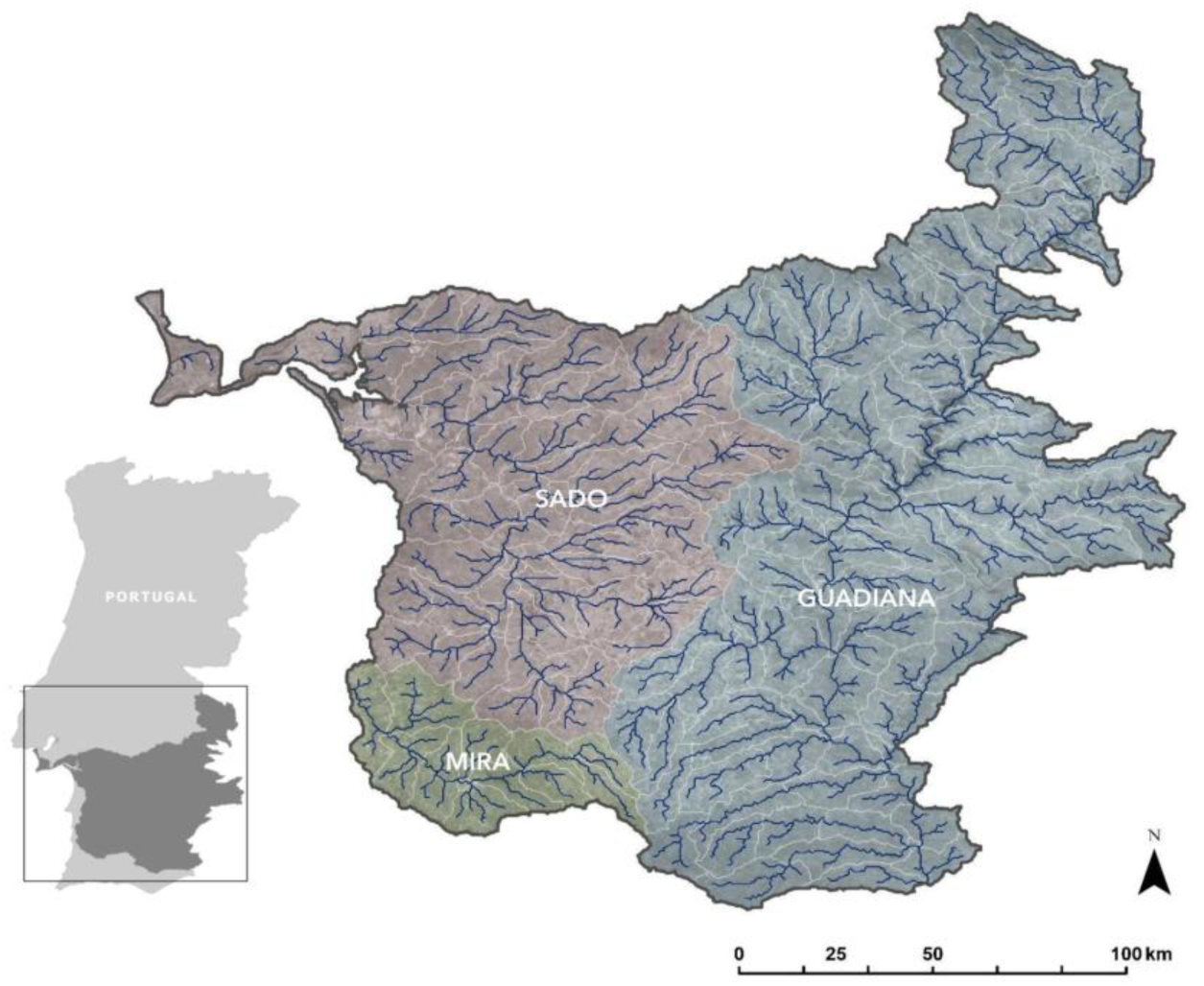
Study area in southern Portugal: the Sado and Mira River Basin District and the Portuguese part of the Guadiana River Basin District divided into planning units, with the river network.

### 2.2 Conservation features

The conservation features were the four native mussels occurring in the area, *Anodonta anatina*, *Potomida littoralis*, *Unio delphinus* and *Unio tumidiformis*, and ten fish species considered suitable hosts (Table 1). Several of these species are of conservation concern: *P. littoralis* and *U. delphinus* are Endangered, *U. tumidiformis* is Critically Endangered, and both *Unio* species are endemic to the Iberian Peninsula. The host fishes are generally less threatened, but *Pseudochondrostoma polylepis* and *Squalius pyrenaicus* are listed as Vulnerable. All host fishes except *Salariopsis fluviatilis* are Iberian endemics.

**Table 1.** Native freshwater mussels and their host fishes, IUCN conservation status, weight used to set targets and number of occupied planning units (PUs; n = 180) predicted by species distribution models (Da Silva et al., 2023, 2024).

| **Species** | **Red List, global / Europe** | **Weight** | **Occupied PUs** | **Host–mussel associations** |
|---|---|---|---|---|
| **Freshwater mussels** |  |  |  |  |
| *Anodonta anatina* (Linnaeus, 1758) | LC / VU | 0.5 | 146 | 10 host fishes |
| *Potomida littoralis* (Cuvier, 1798) | EN / EN | 0.9 | 146 | 8 host fishes |
| *Unio delphinus* Spengler, 1793 | EN / EN | 0.9 | 98 | 8 host fishes |
| *Unio tumidiformis* Castro, 1885 | CR / CR | 1.0 | 109 | 2 host fishes |
| **Host fishes** |  |  |  |  |
| *Cobitis paludica* (de Buen, 1930) | LC | <sup>b</sup> | 179 | *A. anatina* |
| *Luciobarbus bocagei* (Steindachner, 1864) | NT | <sup>b</sup> | 33 | *A. anatina*, *P. littoralis*, *U. delphinus* |
| *Luciobarbus comizo* (Steindachner, 1864) | NT | <sup>b</sup> | 84 | *A. anatina*, *P. littoralis*, *U. delphinus* |
| *Luciobarbus microcephalus* (Almaça, 1967) | NT | <sup>b</sup> | 107 | *A. anatina*, *P. littoralis*, *U. delphinus* |
| *Luciobarbus sclateri* (Günther, 1868) | NT | <sup>b</sup> | 118 | *A. anatina*, *P. littoralis*, *U. delphinus* |
| *Pseudochondrostoma polylepis* (Steindachner, 1864) | VU | <sup>b</sup> | 42 | *A. anatina*, *P. littoralis*, *U. delphinus* |
| *Pseudochondrostoma willkommii* (Steindachner, 1866) | NT | <sup>b</sup> | 96 | *A. anatina*, *P. littoralis*, *U. delphinus* |
| *Salariopsis fluviatilis* (Asso, 1801) | LC | <sup>b</sup> | 47 | *A. anatina* |
| *Squalius alburnoides* (Steindachner, 1866) | LC | <sup>b</sup> | 153 | All four mussels |
| *Squalius pyrenaicus* (Günther, 1868) | VU | <sup>b</sup> | 41 | All four mussels |

<sup>b</sup> Hosts received the weight of their most threatened associated mussel when that mussel has a more threatened category than the fish; LC-Least Concern, VU-Vulnerable, EN-Endangered, CR-Critically Endangered.

Occurrences for all species were taken from ensemble species distribution models (SDMs; Generalized linear models, Generalized additive models, Gradient boosting models and Random Forests) fitted by Da Silva et al. (2023, 2024) to records from 2000–2020. Mussel models used presence–absence data from field surveys, literature, reports and collections, and included a biotic predictor: the maximum predicted occurrence across compatible hosts. Fish models used presence-only records. Each species model retained eight predictors, selected for predictive performance from climate, topography, hydrology, geology, soil, land-cover and human-footprint variables (Da Silva et al., 2023). Models’ binary predictions were obtained through a reclassification of continuous occurrence probability model outputs using the threshold method that maximises the sum of sensitivity and specificity (Liu et al., 2016).

Host compatibility was taken from Reis & Araujo (2009) for *U. tumidiformis* and from Douda et al. (2013) and Lopes-Lima et al. (2020) for *A. anatina*, *U. delphinus* and *P. littoralis*. Stream-level predictions were intersected with sub-basins to produce a binary species-by-PU presence matrix (1,399 occurrences in total).

### 2.3 Threats and management actions

We compiled the threats documented for freshwater bivalves under the IUCN threat classification, together with their pathways and impacts. Pollution, natural system modification and agriculture are the most frequently recorded threats for Palaearctic bivalves (Lopes-Lima et al., 2018). Climate change is recorded less often, but its impacts are disproportionate in Mediterranean rivers (García-Ruiz et al., 2011; Da Silva et al., 2023), so it was retained.

We then kept only threats with spatial data covering every PU at sub-basin resolution or finer. Four threats were retained, each matched to one restoration action (Table 2). Because the source datasets differed in resolution and in whether they quantified magnitude, all threats were coded as binary (present or absent) per PU:

1. Barriers (natural system modification): records of barriers from the AMBER Barrier Atlas (AMBER Consortium, 2020; Belletti et al., 2020) were assigned to PUs, and any PU with at least one barrier was coded as threatened.
2. Cropland (agriculture; proxy for pollution): the proportion of each PU under cropland was computed from the Copernicus High Resolution Layer Croplands 2023 (10 m). Because the distribution was strongly right-skewed, PUs at or above the 75th percentile (≥16.8%) were coded as threatened.
3. Population density (proxy for urban development and other anthropogenic pressures): population density per level-12 sub-basin from HydroATLAS (Linke et al., 2019) was binarised at the 75th percentile (≥21.1 people km⁻²).
4. Climate change: predicted occurrences under current conditions were compared with projections for 2050 under SSP2-4.5 (predictions of ensemble models averaged across eight general circulation models; Da Silva et al., 2023). A PU was coded as threatened when all four mussel species were predicted to be present now and absent in 2050.

**Table 2.**
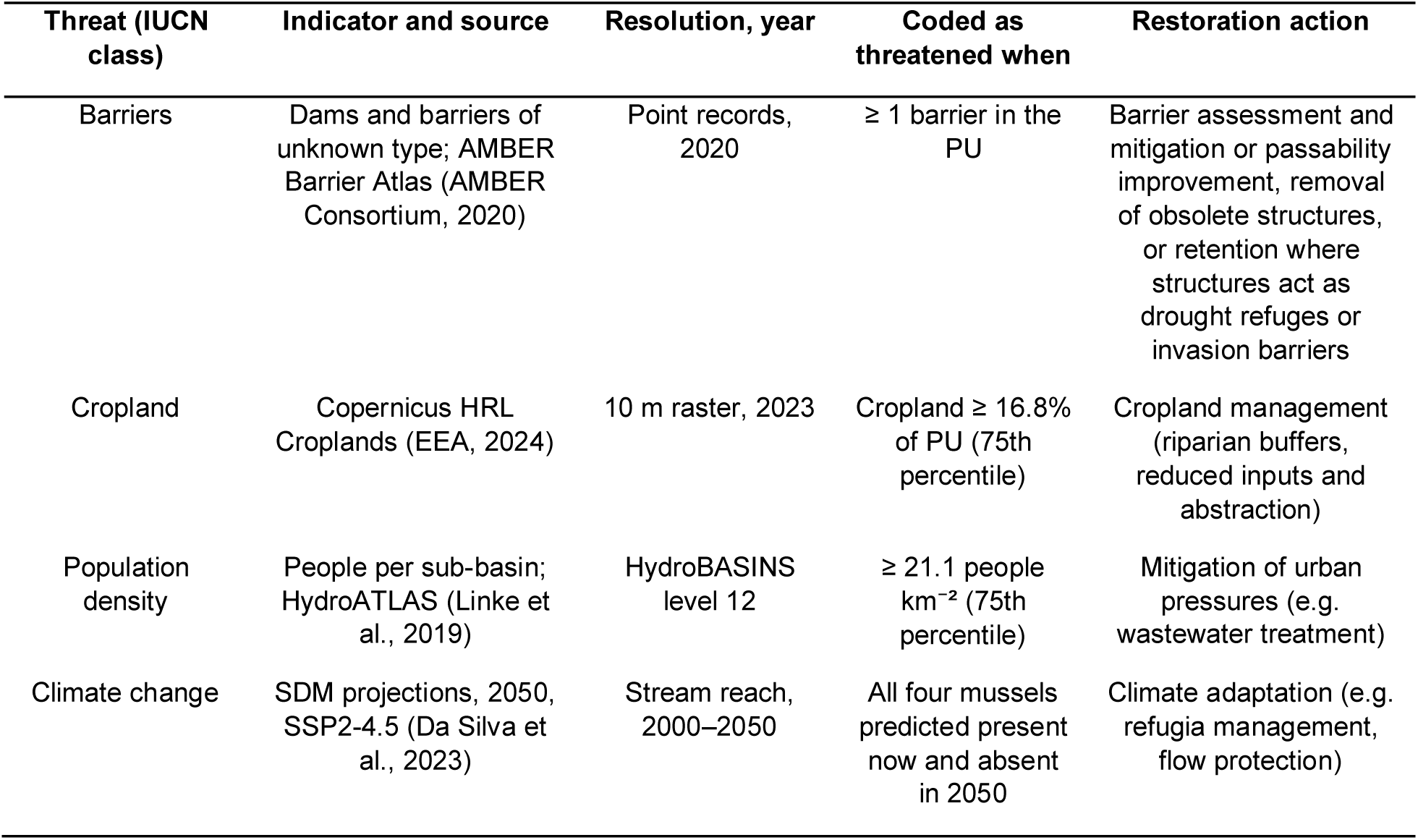
Threats represented in the prioritisation, the spatial indicator and data source for each, the rule used to code a planning unit (PU) as threatened, and the restoration action that abates it.

### 2.4 Optimisation model

We aimed to identify areas for both protection and restoration through the selection of management actions, while minimising overall planning cost and accounting for spatial connectivity. For this purpose, we used *prioriactions*, an R package (version 0.5.0) for multi-action conservation planning (Salgado-Rojas et al., 2023, 2025). The package formulates the problem as a mixed-integer programme, solved with external solvers, that selects for every PU which threats to abate and whether to protect it, so that more than one action can be assigned to the same PU (Fig. 2). Two kinds of benefit contribute to the targets: a feature gains a protection (conservation) benefit in a selected PU only where no threat is present, and a restoration (recovery) benefit proportional to the share of co-occurring threats that are abated. All features were treated as sensitive to all four threats. We used the MinimizeCosts formulation to find the least-cost set of PUs and actions that meets all targets, subject to a connectivity penalty. The benefit function was cubic (curve = 3), approximated by three linear segments (segments = 3), which balances accuracy against solving time (Salgado-Rojas et al., 2020). Models were solved with Gurobi (version 13) in R (version 4.6.1).

**Figure 2.**
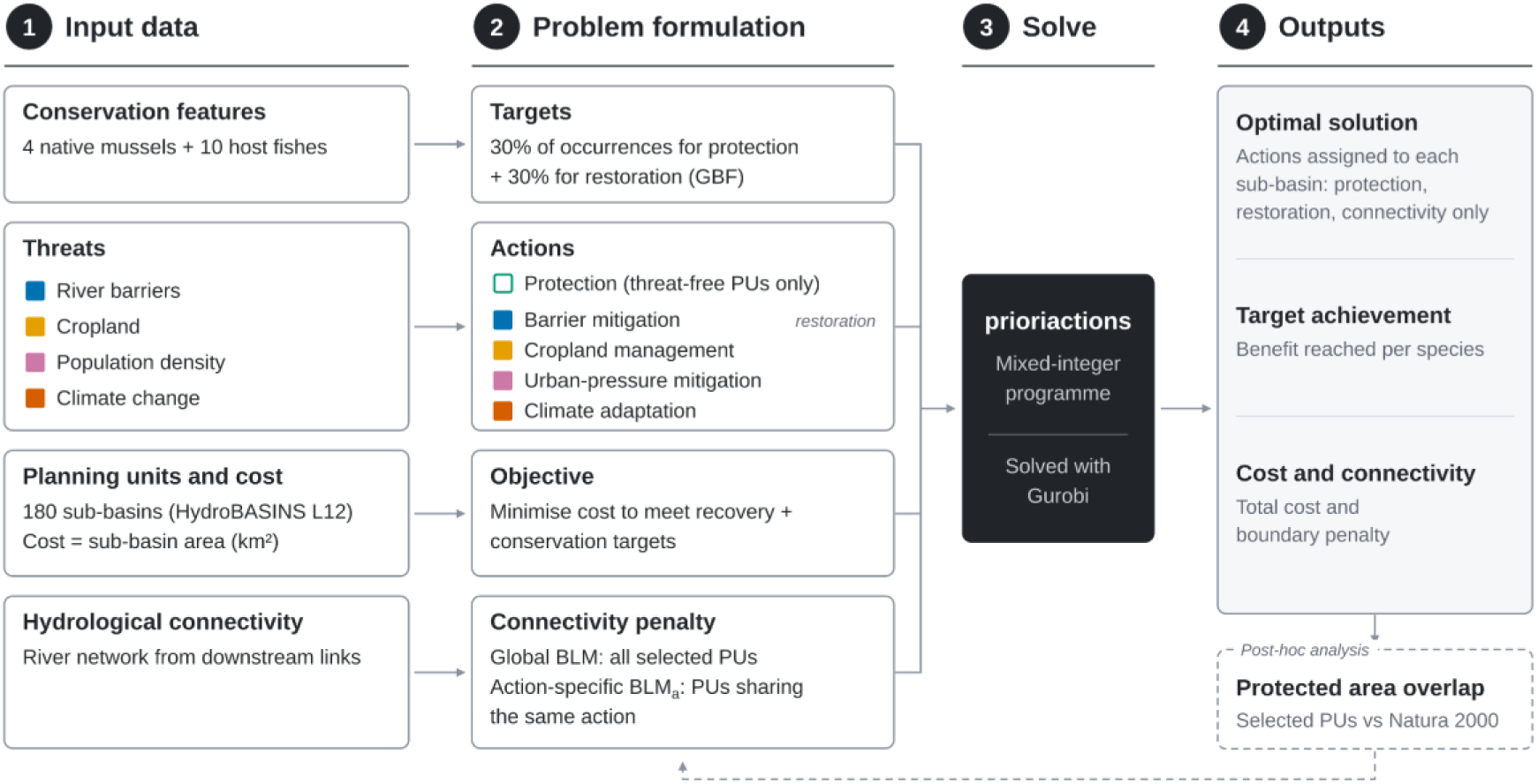
Workflow of the multi-action prioritisation. Inputs (1) define targets, actions, costs and connectivity (2), which *prioriactions* solves as a mixed-integer programme with Gurobi (3) to produce the optimal allocation of protection and threat-specific restoration actions across sub-basins (4). Colours link each threat to the restoration action that abates it.

All PUs were left unlocked, and existing protected areas were not used as constraints so that their overlap with the solution could be evaluated independently. As monetary cost estimates were unavailable, PU area (km²) was used as a proxy for monitoring and management cost, assuming that effort scales with area. Each restoration action was assigned a nominal cost of one unit per PU, equal for all four actions, because the implementation of each action is not yet specified at the sub-basin scale. Costs reported in the Results refer to the area-based cost only.

Targets were informed by the 30% protection and 30% restoration goals of the GBF (CBD, 2022): the total target for each action type was set to 30% of all occurrences and distributed among species according to extinction risk. IUCN Red List categories were converted to weights (VU = 0.5, EN = 0.9, CR = 1.0; IUCN, 2026). Where a host fish was less threatened than its most threatened associated mussel, the host received that mussel’s weight, reflecting the mussel’s dependence on host availability. The target for species *i*, applied separately to protection and to restoration, was (Eq. 1):

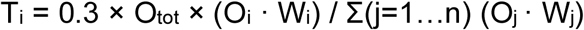

Where *Oᵢ* is the number of PUs occupied by species *i*, *Wᵢ* its weight, and *Oₜₒₜ* the total number of occurrences across all species (1,399). Summed over both action types, targets thus equalled 60% of all occurrences (839), with more threatened species receiving proportionally larger targets. The sensitivity of the solution to alternative target levels was explored with the *evalTarget* function of *prioriactions*.

To account for ecological connectivity, a connectivity penalty was incorporated into the optimization following Hermoso et al. (2011a). A penalty was incurred whenever hydrologically connected upstream or downstream PUs were not selected together with a selected PU. Consequently, fragmented solutions received higher penalties, whereas spatially connected solutions were favoured. To reflect the natural decline in ecological influence with increasing hydrological distance, the boundary value between two connected PU (i and j) was calculated as the inverse square root of their hydrological distance (*C*_ij_=1/√*d*_ij_). This distance-decay function assigns higher boundary values to nearby PUs, with progressively less influence at greater distances. The strength of the connectivity penalty was controlled by two boundary length modifiers (BLMs): a global BLM, applied to all selected PUs regardless of action, and action-specific BLMs (BLMₐ), applied only among PUs assigned the same action. Both were calibrated by generating the optimal solution for BLM values from 0 to 150 and plotting connectivity against cost (Serra-Sogas et al., 2020). For each modifier, we selected the value beyond which further gains in connectivity required disproportionate increases in cost.

The optimal solution was mapped in ArcGIS Pro. We then report the number and area of PUs selected for protection, restoration and connectivity, the frequency of each action, target achievement per species, and the overlap between PUs selected for protection and the existing Natura 2000 network.

## 3. Results

### 3.1 Connectivity calibration

Relative to the unconstrained solution, penalising fragmentation reduced the boundary penalty by 80% for a 65% increase in cost (Table 3). Connectivity rose steeply up to a global BLM of 10 and almost linearly with cost thereafter (Fig. 3). We retained BLM = 32, beyond which each further gain in connectivity became more costly. With the global BLM alone, actions targeting barriers and cropland remained fragmented, so action-specific modifiers were added for barriers (BLMₐ = 20), cropland (20) and climate change (30). No modifier was applied to population density because this pressure cannot be removed structurally and there is no clear ecological rationale for clustering its mitigation.

**Figure 3.**
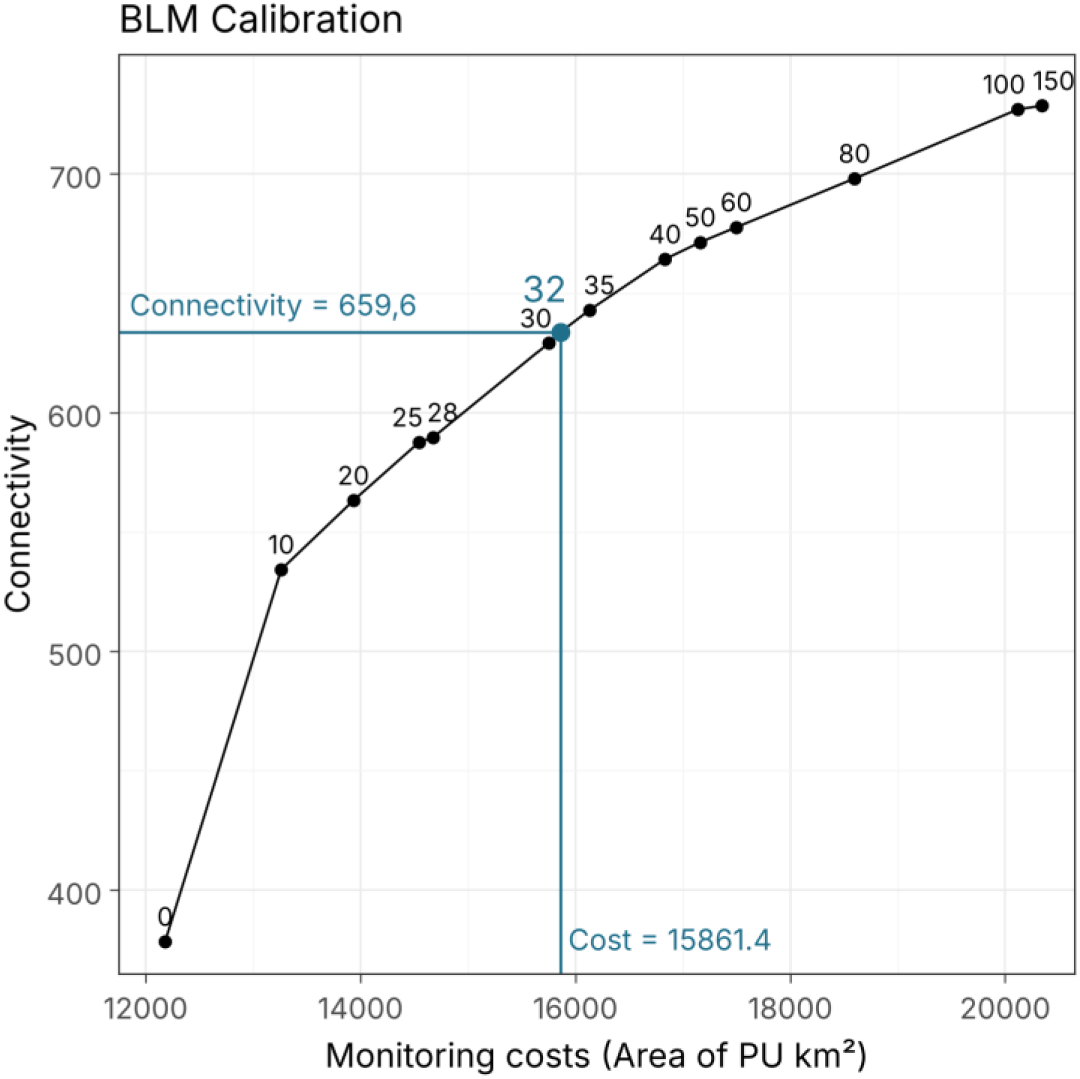
Calibration of the global boundary length modifier (BLM). Points show monitoring cost (summed area of selected planning units) against connectivity score for global BLM values of 0– 150, with the final action-specific modifiers included. The selected value (BLM = 32) is highlighted.

**Table 3.** Monitoring cost and boundary penalty under alternative connectivity settings. Cost is the summed area of selected planning units (km²). Lower penalties indicate more connected solutions.

| **Setting** | **Global BLM** | **Action BLM<sub>a</sub> (barriers / cropland / population / climate)** | **Cost (km<sup>2</sup>)** | **Boundary penalty** |
|---|---|---|---|---|
| No connectivity | 0 | 0 / 0 / 0 / 0 | 9,640.9 | 344.0 |
| Global penalty only | 32 | 0 / 0 / 0 / 0 | 14,481.9 | 109.2 |
| Final solution | 32 | 20 / 20 / 0 / 30 | 15,861.4 | 69.4 |
| **Action (threat abated)** | **BLM<sub>a</sub>** | **PUs with action** | **Action-specific penalty** |  |
| Barrier mitigation | 20 | 51 | 5.59 |  |
| Cropland management | 20 | 28 | 1.71 |  |
| Population-pressure mitigation | 0 | 11 | 20.37 |  |
| Climate adaptation | 30 | 7 | 0.00 |  |

Adding the action-specific modifiers lowered the penalty from 109.2 to 69.4 (≈20% of the maximum observed) and raised cost by 9.5%, placing the solution at 45% of the calibrated cost range. Population-pressure mitigation, which had no action-specific penalty, was the most fragmented action (Table 3).

### 3.2 Spatial prioritisation

The optimal solution selected 136 of the 180 PUs, covering about 15,861 km², or 70% of the study area. Restoration dominated with 76 PUs targeted for at least one restoration action (9,857 km²), 55 were selected for protection (5,683 km²) and five were selected only to maintain connectivity (322 km²; Fig. 4). Up to three actions were assigned to the same PU. Barrier mitigation was by far the most frequent action (51 PUs), followed by cropland management (28), population-pressure mitigation (11) and climate adaptation (7) (Fig. 5).

**Figure 4.**
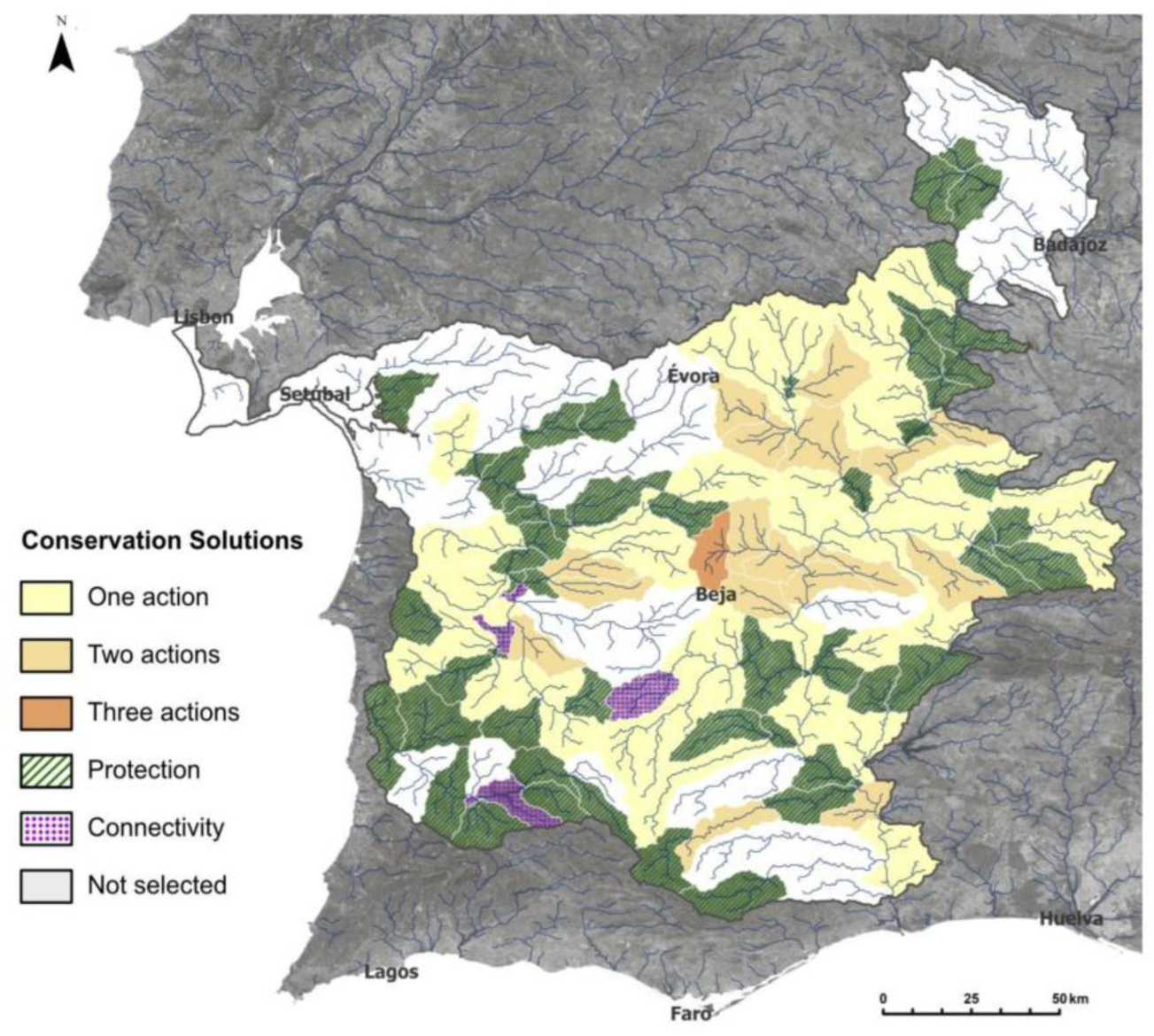
Optimal multi-action solution. Sub-basins are shaded by the number of restoration actions assigned (one to three), hatched where selected for protection, and dotted where selected only to maintain connectivity.

**Figure 5.**
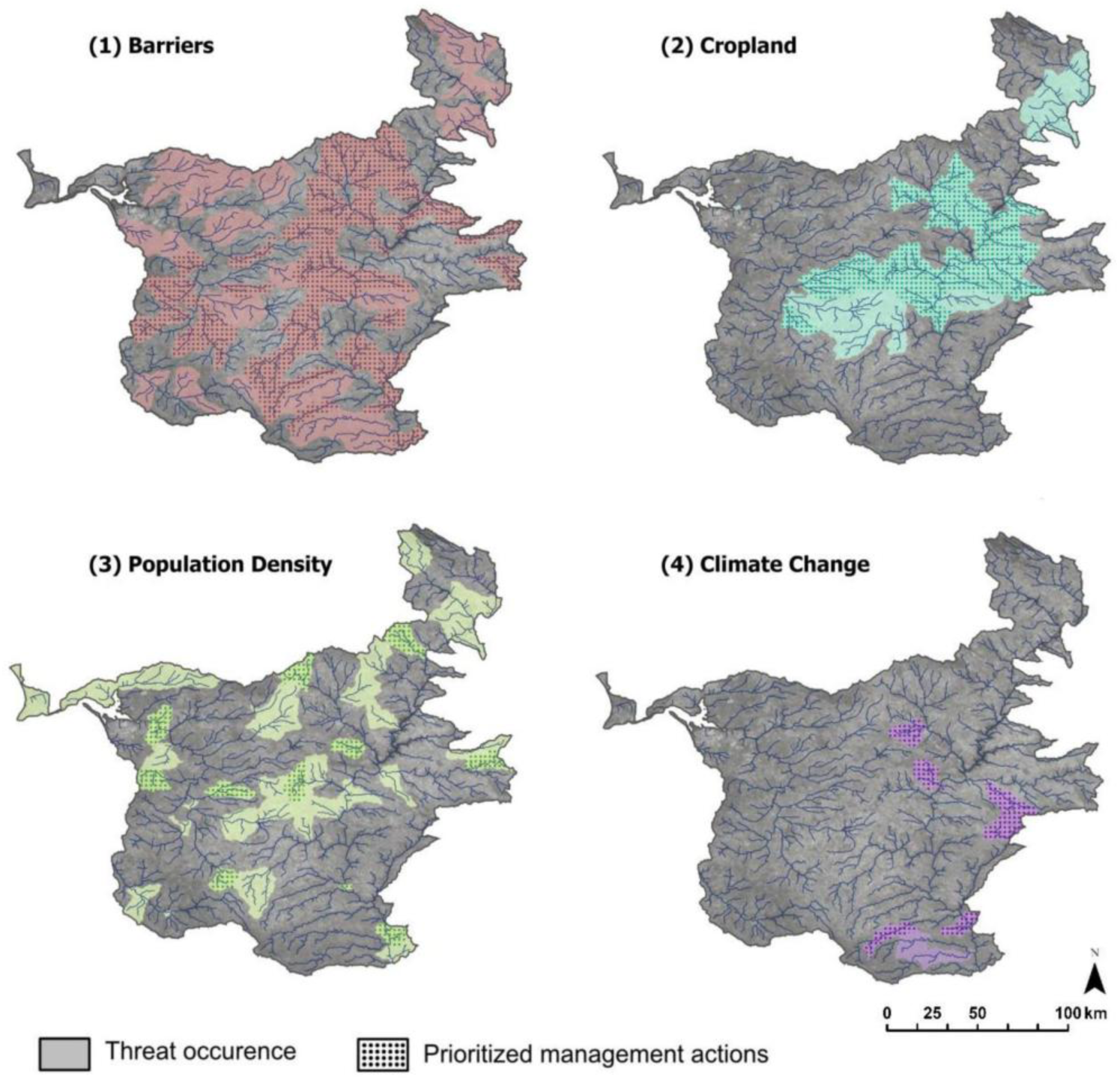
Distribution of the four threats and of the sub-basins prioritised to abate each: **(1)** barriers, **(2)** cropland, **(3)** population density, and **(4)** climate change. Coloured polygons show sub-basins where the threat occurs, and hatched polygons show sub-basins selected for the corresponding action.

The actions were spatially segregated, with barrier mitigation extending across most of the Sado and the central Guadiana, cropland management concentrated on the agricultural plateau between Évora and Beja, and climate adaptation forming small clusters in the south-eastern Guadiana (Fig. 5). Protection was concentrated in headwater sub-basins on the margins of the region: the Mira and southern Guadiana tributaries, the western Sado and sub-basins along the border with Spain.

### 3.3 Target achievement

The solution secured 997 species occurrences (417 protected and 580 restored), 71% of all occurrences and above the combined target of 839 (60%). Restoration targets were met for all 14 species (Table 4). Protection targets, in contrast, were met for only four species (*A. anatina, U. delphinus, Cobitis paludica* and *Salariopsis fluviatilis*), with shortfalls between 2.8–27.1% for the others.

**Table 4.**
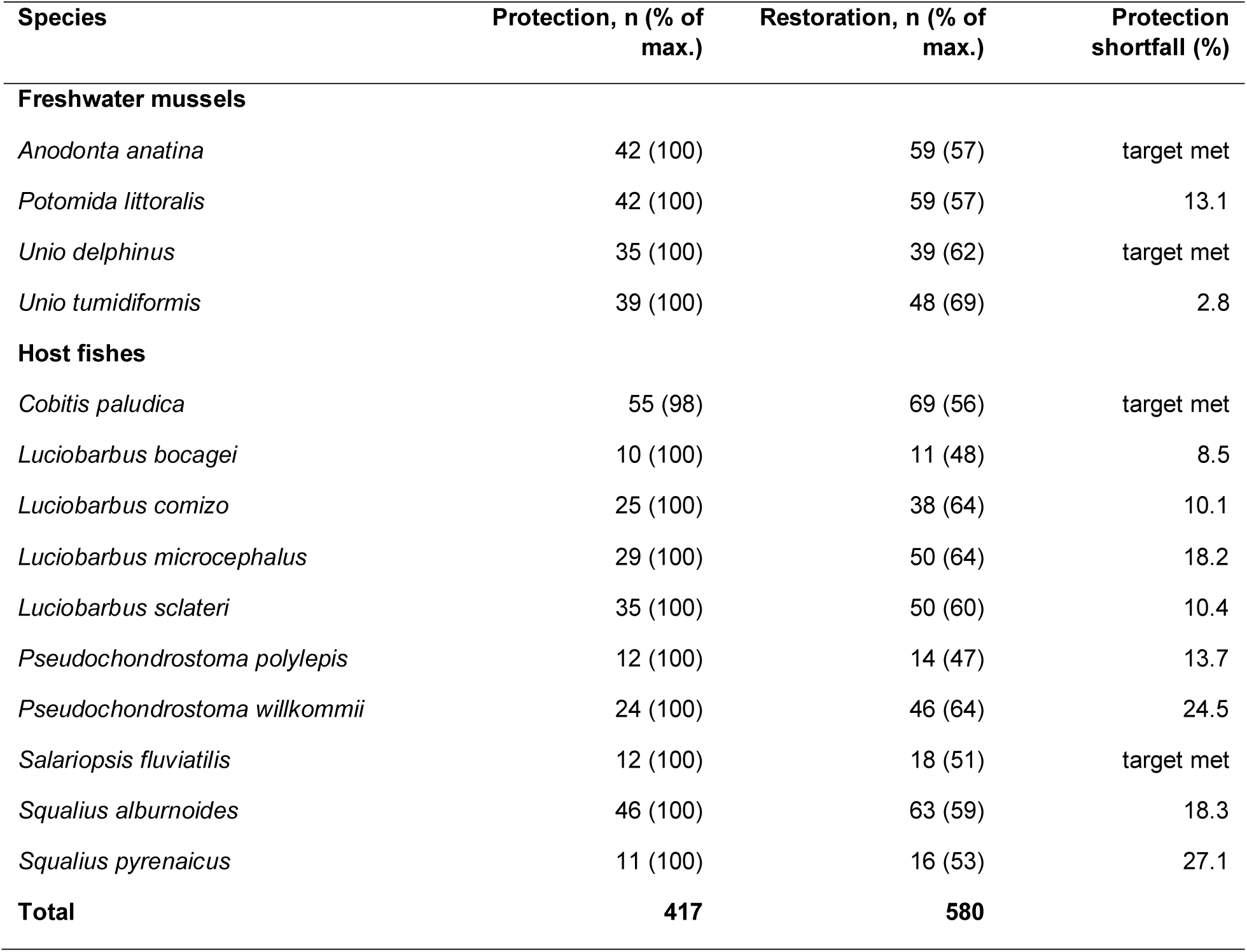
Conservation benefit achieved per species, as number of occupied planning units protected or restored and percentage of the maximum benefit attainable in the study area. Shortfall is the proportion of the protection target that could not be met.

These shortfalls were not an artefact of the optimisation, as the solution captured 100% of the maximum achievable protection benefit for 13 species and 98% for *C. paludica*. The ceiling was set by the number of threat-free PUs in which each species occurred. Among mussels, the protection shortfall was 13.1% for *P. littoralis* and 2.8% for the Critically Endangered *U. tumidiformis*. Shortfalls were largest for host fishes with restricted ranges in the most impacted sub-basins, notably *Squalius pyrenaicus* (27.1%) and *Pseudochondrostoma willkommii* (24.5%).

### 3.4 Overlap with the protected area network

PUs prioritised for protection overlapped little with the existing protected area network (Fig. 6). Only 34% of the protected area network fell within PUs selected for protection, and 84% of the area prioritised for protection lay outside it. Conversely, several Natura 2000 stretches of the main Guadiana River were not prioritised for protection, because they are affected by barriers or other pressures and therefore could not provide protection benefit.

**Figure 6.**
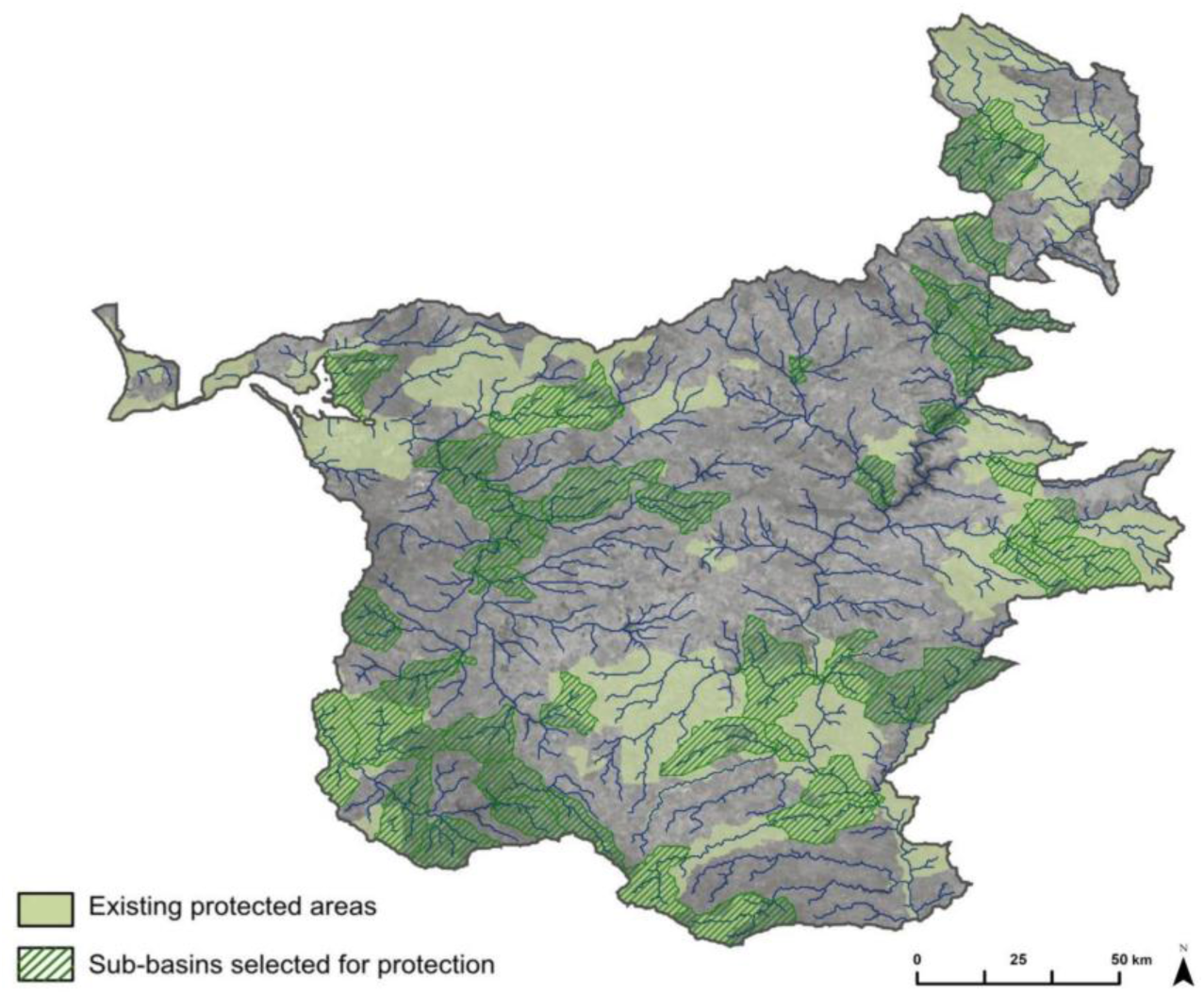
Overlap of the existing protected area network and the planning units prioritised for protection in this study. Light green polygons represent existing protected areas, whereas hatched polygons indicate the planning units selected for protection.

## 4. Discussion

The optimal plan for mussel–host systems in southern Portugal is as much a restoration plan as a protection plan. All three expectations were supported: threat-free sub-basins were too few to meet most protection targets, priority areas for protection lay largely outside existing protected areas, and action-specific connectivity penalties clustered actions at a modest additional cost (9.5%). Below we discuss what these results mean for mussel conservation, what the model does not capture, and how the plan should be used.

### 4.1 Restoration as the core of Mediterranean mussel conservation

The dominance of restoration reflects how widespread threats are across the three Mediterranean basins studied. Protection benefit could only accrue in sub-basins without any of the four threats, and the solution reached the maximum attainable protection benefit for 13 of the 14 species. Protection shortfalls therefore measure how little threat-free habitat remains under our threat definitions, rather than a limitation of the optimisation. This pattern is consistent with the widespread degradation of Iberian rivers (Hermoso et al., 2011b; Sabater et al., 2022) and with the collapse of mussel populations documented across Portugal (Lopes-Lima et al., 2023). A single barrier of any type led to the exclusion of a sub-basin from protection, and the cropland and population thresholds classified a quarter of the sub-basins as threatened by construction. Less strict definitions, such as barrier density or a percentile threshold, would increase the number of sub-basins available for protection.

This result highlights the need for freshwater SCP and protected area design that explicitly incorporate restoration targets. As most units carry at least one threat, a protection-only formulation would either fail its targets or select degraded units whose features are unlikely to persist. Our results support the view that, for Mediterranean mussels, area-based measures need to be coupled with active threat abatement (Da Silva et al., 2023; Lopes-Lima et al., 2023; Sousa et al., 2023). This is also the logic of the GBF, which pairs its protection target with a restoration target of equal size (CBD, 2022). The multi-action framework makes this pairing explicit and spatial and avoids the conventional assumption that every threat in a selected site must be abated together (Cattarino et al., 2015; Salgado-Rojas et al., 2025).

Barrier mitigation was the most frequent action, which is consistent with the scale of fragmentation in European rivers (Belletti et al., 2020) and the barrier-removal objective of the EU Nature Restoration Regulation. For mussels, barriers can alter flow and sediment regimes and block the movement of the host fishes on which recruitment and dispersal depend (Vaughn & Taylor, 1999; Modesto et al., 2018; Sousa et al., 2020). On the Iberian Peninsula, nearly 87% of freshwater fish species show migratory behaviour, including many potamodromous species adapted to Mediterranean and Atlantic hydrological regimes (Ordeix & Casals, 2024; Rato et al., 2024) which makes barrier mitigation, rather than removal per se, a priority for mussel conservation.

### 4.2 Protecting the mussel–host interaction

Most conservation plans for freshwater mussels treat them as stand-alone features, even though their life cycle cannot be completed without a compatible fish. Here, host dependence entered the plan at two levels: mussel distribution models included host availability as a predictor, and host fishes were planning features whose targets were tied to the extinction risk of their mussels. This is seldom done: most planning approaches disregard biotic interactions, even those essential for species survival, dispersal, reproduction or feeding (Nogueira et al., 2023; Da Silva et al., 2024). Building on those area-based prioritisations, our approach links the mussel–host interaction to specific threat-abatement decisions rather than leaving it to post hoc interpretation.

Because mussel persistence depends on functional mussel–host relationships, the legal status of both mussels and hosts matters. Four of the ten host fishes are listed in Annex II of the EU Habitats Directive (92/43/EEC): *Squalius alburnoides*, *Luciobarbus comizo* and *Pseudochondrostoma polylepis*, the latter entry also covering *P. willkommii* (listed as *Chondrostoma polylepis*, “including *C. willkommi*”). The remaining barbels, *L. bocagei*, *L. microcephalus* and *L. sclateri*, fall under *Barbus* spp. in Annex V, which regulates exploitation but does not require site protection. By contrast, only one of the four mussels, *U. tumidiformis* (reported under *Unio crassus*), is covered by the Directive, and *A. anatina*, *P. littoralis* and *U. delphinus* receive no protection under it. Protecting the hosts might not provide an effective umbrella for these mussels, as measures aimed at fish might not automatically address the mussels’ own requirements, such as stable sediments, adequate water quality and quantity, and the temporal overlap between host presence and glochidial release (Modesto et al., 2018; Sousa et al., 2023). Mussels therefore need legal protection in their own right rather than relying on indirect benefits from the protection of their hosts.

### 4.3 Small barriers as drought refuges: field assessment before restoration

The prominence of barrier mitigation in the optimal plan must be interpreted with caution, because not every artificial barrier is a threat to freshwater mussels. The barrier threat was defined as the presence of at least one AMBER record in a sub-basin, and most barriers in European rivers are small structures such as weirs, fords and culverts rather than large dams (Belletti et al., 2020). In intermittent Mediterranean streams, small weirs are often passable during winter and spring high flows, when most potamodromous hosts migrate (Ordeix & Casals, 2024; Rato et al., 2024), yet retain water through the dry season, when the pools they create may be the only permanent water left in a reach. Such anthropogenic habitats can hold important mussel populations and act as drought refuges for both mussels and their host fishes (Sousa et al., 2021), as well as water sources for riparian and terrestrial fauna, a role that is likely to grow as droughts become more frequent and severe (Da Silva et al., 2023).

Removing these structures could therefore cause the loss of the very populations the plan aims to conserve. Mussels have limited mobility, and the drawdown of a retained pool can strand them and expose them to desiccation and high temperatures, as observed during extreme droughts (Nogueira et al., 2021b). Removal can also facilitate the upstream spread of non-native species, which may benefit more from restored connectivity than native populations (Dolan et al., 2025, 2026). Retained water, in turn, can warm and lose oxygen, reduce downstream flow and favour lentic non-native species such as *Lepomis gibbosus* and *Gambusia holbrooki* (Ilhéu et al., 2014). The net effect of each structure therefore depends on local context and cannot be inferred from its presence in a barrier inventory.

Before any restoration action, barriers in priority sub-basins should be assessed in the field and case by case. This assessment should consider at least the height and passability of the structure, the presence of mussels and host fishes in the retained pool and downstream, the permanence of water during the dry season, and the presence of non-native species. Where a structure holds mussels or acts as a drought refuge, restoration should in most cases rely on fish passes or other measures that restore host-fish movement while retaining the pool, combined with habitat restoration upstream and downstream, rather than on removal. Removal should be reserved for obsolete structures with no refuge value, or for cases where it brings clear gains for native species without risking the loss of mussel populations. Barrier mitigation in the optimal plan should therefore be read as an indication of where fragmentation may affect mussel–host systems, not as a list of structures to be removed.

### 4.4 Gaps in the protected area network

The weak overlap with existing protected areas confirms that Iberian reserve networks, designed mainly for terrestrial species, protect freshwater biodiversity poorly (Araújo et al., 2007; Hermoso et al., 2015a; Nogueira et al., 2021a, c). Natura 2000 stretches of the Guadiana River were not prioritised for protection because they are affected by barriers and other pressures, but they may still be valuable restoration targets. Priority sub-basins adjacent to existing sites are the most tractable candidates for extending the network, or for recognition as other effective area-based conservation measures, as recommended for European freshwater bivalves (Zając et al., 2026). These results come at a sensitive time for EU nature policy as the European Commission is reviewing the Birds and Habitats Directives to identify opportunities for simplification and has announced a revision of the Water Framework Directive. Our results illustrate how strongly freshwater mussel conservation in southern Portugal depends on these instruments. Any weakening of protection standards or restoration obligations would widen the gap between where conservation is needed and where it is legally supported.

## 5. Limitations

A sub-basin was considered threatened by climate change only where all four mussels were projected to disappear by 2050. Refugia management as climate adaptation can buffer local losses but cannot reverse the regional loss of climatic suitability, so the restoration benefit is likely optimistic. A dynamic approach that prioritises considering future suitable habitats and the barriers that separate them from current populations would be a more appropriate way to integrate climate change into multi-action planning.

Also, the optimal solution relies on proxies as cost was represented by PU area, and all actions were assumed to cost the same. The plan therefore minimises area rather than monetary or opportunity cost. In southern Portugal, the opportunity cost of cropland management on irrigated land will differ greatly from that of removing an obsolete weir, and neither depends on sub-basin area. Selecting 70% of the region also limits the plan’s value as a ranking of where to act first.

Action-specific penalties produced coherent blocks for barrier, cropland and climate actions, while population-pressure actions remained scattered. Clustering actions should increase their effectiveness, because many freshwater threats propagate along the river network, without a substantial increase in cost (Linke et al., 2007). Our penalty, however, was symmetric and based on the hydrological connectivity. In rivers, connectivity is directional: barriers isolate upstream reaches and pollution propagates downstream (Hermoso et al., 2011a; Beger et al., 2022). This is exacerbated in intermittent Mediterranean streams, where isolation also results from highly variable seasonal precipitation patterns (Hermoso et al., 2012). Asymmetric penalties, or penalties weighted by river length, would better capture this and could change the ranking of barrier actions.

Spatial prioritisations are more often produced than used, partly because they optimise technical and economic criteria while ignoring the social and political conditions of implementation (Knight et al., 2008; Araújo, 2025). We therefore offer this plan as an input to co-design with water managers, farmers and municipalities. Alternative portfolio scenarios, for example with budget limits or excluding actions that stakeholders reject, are straightforward to produce with *prioriactions* and provide a better basis for negotiation than a single imposed optimal solution (Araújo, 2025; Giakoumi et al., 2025).

To address these limitations, the analysis should be repeated at the reach scale within priority sub-basins, with barriers characterised by type, height and passability, cropland by intensity and distance to the channel, and climate exposure by projected drying. Priority areas should be validated in the field, and environmental DNA offers an efficient way to confirm mussel and host presence across many sites (Prié et al., 2023). Invasive species, one of the main threats to mussels (Lopes-Lima et al., 2018), were not included because complete spatial data were lacking, and should be incorporated when such data become available. The set of actions could also be broadened to include surveys of poorly known units and, for the species most at risk, translocation, captive breeding and propagation (Geist et al., 2023; Aldridge et al., 2023). Finally, action-specific costs and stakeholder-defined targets would allow the connectivity penalties to be recalibrated against a real budget.

## 6. Conclusions

Most freshwater conservation plans are often focused on where to protect. Our case study of freshwater mussels and their host fishes in southern Portugal shows that, in degraded Mediterranean rivers, the more useful question is what to do where. When protection and threat-specific restoration were planned jointly, restoration dominated the optimal solution, every restoration target was met, and protection targets were unattainable for most species because few sub-basins remain free of threats. Priority areas for protection lay largely outside the Natura 2000 network, and barrier mitigation emerged as the most widespread action, with the potential to restore both habitat and the host-fish movement on which mussels depend. However, barrier actions should not be prioritised solely on connectivity gains: in intermittent streams, small weirs may retain the only permanent pools during severe droughts, acting as critical refuges for mussels. Similarly, barrier removal can facilitate the upstream spread of non-native species, which may benefit more from restored connectivity than native populations. The ecological role of each barrier, as a drought refuge and as a barrier to invasion, should therefore be assessed before its removal.

This work shows that in heavily modified catchments, area-based targets cannot be met by protection alone and should be paired with explicit restoration targets, as the Global Biodiversity Framework and the EU Nature Restoration Regulation already envisage. Also, mussels and their hosts should be planned as a single conservation unit, because protecting either alone does not secure the interaction on which mussel recruitment depends. Lastly, the balance between protection and restoration depends on how threats and costs are defined, so these choices should be reported transparently and tested with stakeholders. The framework is transferable to other freshwater taxa with obligate interactions and to other catchments. Its practical value will depend on better threat and cost data, explicit treatment of uncertainty, and co-design with the people who will implement it.

## Acknowledgements

This work was supported by the project “Salvar as Náiades do Sul” (EBM, 2024) funded by Viridia - Conservation in Action. The project focuses on this region and aims to establish an ark and a reintroduction programme to recover native freshwater mussel populations.

## Author contributions: CRediT

**TS**: Data curation, Formal analysis, Methodology, Writing – review and editing; **MLL**: Data curation, Project administration, Writing – review and editing; **RS**: Data curation, Investigation, Writing – review and editing; **JPDS**: Writing – review and editing; **RM**: Writing – review and editing; **NF**: Writing – review and editing: **JGN**: Data curation, Formal analysis, Methodology, Supervision, Writing – original draft.

## Declaration of generative AI and AI-assisted technologies in the manuscript preparation process

During the preparation of this work, the authors used Claude (Opus 5.5, Anthropic) in order to assist the preparation of the Graphical Abstract, the workflow of Figure 1, and to check grammar. After using this service, the authors reviewed and edited the content as needed and take full responsibility for the content of the published article.

## Notes

### Competing Interest Statement

The authors have declared no competing interest.

## References

1. Aldridge, D. C., I. S. Ollard, Y. V. Bespalaya, I. N. Bolotov, K. Douda, J. Geist, W. R. Haag, M. W. Klunzinger, M. Lopes-Lima, M. C. Mlambo, N. Riccardi, R. Sousa, D. L. Strayer, S. H. Torres, C. C. Vaughn, T. Zając & A. Zieritz, 2023. Freshwater mussel conservation: a global horizon scan of emerging threats and opportunities. Global Change Biology 29: 575– 589. 10.1111/gcb.16510.

2. AMBER Consortium, 2020. The AMBER Barrier Atlas. A pan-European database of artificial instream barriers. Version 1.0. https://amber.international/european-barrier-atlas/. 10.6084/m9.figshare.12629051.

3. Araújo, M. B., 2025. Conflicting rationalities limit the uptake of spatial conservation prioritizations. Nature Reviews Biodiversity. 10.1038/s44358-025-00042-z.

4. Araújo, M. B., J. M. Lobo & J. C. Moreno, 2007. The effectiveness of Iberian protected areas in conserving terrestrial biodiversity. Conservation Biology 21: 1423–1432. 10.1111/j.1523-1739.2007.00827.x.

5. Beger, M., A. Metaxas, A. C. Balbar, J. A. McGowan, R. Daigle, C. D. Kuempel, et al., 2022. Demystifying ecological connectivity for actionable spatial conservation planning. Trends in Ecology & Evolution 37: 1079– 1091. 10.1016/j.tree.2022.09.002.

6. Belletti, B., C. Garcia de Leaniz, J. Jones, S. Bizzi, L. Börger, G. Segura, et al., 2020. More than one million barriers fragment Europe’s rivers. Nature 588: 436–441. 10.1038/s41586-020-3005-2.

7. Benson, J. A., B. A. Stewart, P. G. Close & A. J. Lymbery, 2021. Freshwater mussels in Mediterranean-climate regions: species richness, conservation status, threats, and conservation actions needed. Aquatic Conservation: Marine and Freshwater Ecosystems 31: 708–728. 10.1002/aqc.3511.

8. Beyer, H. L., Y. Dujardin, M. E. Watts & H. P. Possingham, 2016. Solving conservation planning problems with integer linear programming. Ecological Modelling 328: 14–22. 10.1016/j.ecolmodel.2016.02.005.

9. Böhm, M., N. I. Dewhurst-Richman, M. Seddon, S. E. H. Ledger, C. Albrecht, D. Allen, et al., 2021. The conservation status of the world’s freshwater molluscs. Hydrobiologia 848: 3231–3254. 10.1007/s10750-020-04385-w.

10. Cattarino, L., V. Hermoso, J. Carwardine, M. J. Kennard & S. Linke, 2015. Multi-action planning for threat management: a novel approach for the spatial prioritization of conservation actions. PLoS ONE 10: e0128027. 10.1371/journal.pone.0128027.

11. CBD, 2022. Kunming-Montreal Global Biodiversity Framework. Decision 15/4. Secretariat of the Convention on Biological Diversity, Montreal. https://www.cbd.int/doc/decisions/cop-15/cop-15-dec-04-en.pdf.

12. Cushway, K. C., J. Geist & A. N. Schwalb, 2025. Surviving global change: a review of the impacts of drought and dewatering on freshwater mussels. Biological Reviews 100: 275–307. 10.1111/brv.13142.

13. Da Silva, J. P., D. V. Gonçalves, M. Lopes-Lima, P. M. Anastácio, F. Banha, E. Frimpong, M. Gama, R. Miranda, J. Reis, A. F. Filipe & R. Sousa, 2022. Predicting climatic threats to an endangered freshwater mussel in Europe: the need to account for fish hosts. Freshwater Biology 67: 842– 856. 10.1111/fwb.13885.

14. Da Silva, J. P., R. Sousa, D. V. Gonçalves, R. Miranda, J. Reis, A. Teixeira, S. Varandas, M. Lopes-Lima & A. F. Filipe, 2023. Streams in the Mediterranean region are not for mussels: predicting extinctions and range contractions under future climate change. Science of the Total Environment 883: 163689. 10.1016/j.scitotenv.2023.163689.

15. Da Silva, J. P., V. Hermoso, M. Lopes-Lima, R. Miranda, A. F. Filipe & R. Sousa, 2024. The role of connectivity in conservation planning for species with obligatory interactions: prospects for future climate scenarios. Global Change Biology 30: e17169. 10.1111/gcb.17169.

16. Dolan, E. J., I. Soto, J. T. Dick, F. He & R. N. Cuthbert, 2025. Riverine barrier removals could proliferate biological invasions. Global Change Biology 31: e70093. 10.1111/gcb.70093.

17. Dolan, E. J., I. Soto, J. D. Olden, J. D. Tonkin, F. He, L. Carneiro, et al., 2026. Native and non-native populations respond unevenly to river barrier removals. Global Change Biology 32: e70941. 10.1111/gcb.70941.

18. Douda, K., M. Lopes-Lima, M. Hinzmann, J. Machado, S. Varandas, A. Teixeira & R. Sousa, 2013. Biotic homogenization as a threat to native affiliate species: fish introductions dilute freshwater mussel’s host resources. Diversity and Distributions 19: 933–942. 10.1111/ddi.12044.

19. EBM, 2024. Salvar as Náiades do Sul. Associação Estação Biológica de Mértola. https://viridia.pt/salvar-as-naiades-do-sul/.

20. EEA, 2024. High Resolution Layer Croplands 2023. Copernicus Land Monitoring Service, European Environment Agency. 10.2909/9db29b07-5968-4ce08351-1e356b3d7d47.

21. Eveleens, R. A. & C. M. Febria, 2022. A systematic review of the global freshwater mussel restoration toolbox. Aquatic Conservation: Marine and Freshwater Ecosystems 32: 186–198. 10.1002/aqc.3750.

22. Filipe, A. F., J. E. Lawrence & N. Bonada, 2013. Vulnerability of stream biota to climate change in mediterranean climate regions: a synthesis of ecological responses and conservation challenges. Hydrobiologia 719: 331–351. 10.1007/s10750-012-1244-4.

23. Galiana, N. & M. B. Araújo, 2026. Biotic interactions biogeography: a framework for understanding how species interactions shape biodiversity patterns across scales. PLoS Biology 24: e3003813. 10.1371/journal.pbio.3003813.

24. García-Ruiz, J. M., J. I. López-Moreno, S. M. Vicente-Serrano, T. Lasanta-Martínez & S. Beguería, 2011. Mediterranean water resources in a global change scenario. Earth-Science Reviews 105: 121–139. 10.1016/j.earscirev.2011.01.006.

25. Geist, J., F. Thielen, L. Lavictoire, R. Hoess, R. Altmueller, M. Baudrimont, et al., 2023. Captive breeding of European freshwater mussels as a conservation tool: a review. Aquatic Conservation: Marine and Freshwater Ecosystems 33: 1321–1359. 10.1002/aqc.4018.

26. Giakoumi, S., A. J. Richardson, A. Doxa, S. Moro, M. Andrello, J. O. Hanson, V. Hermoso, et al., 2025. Advances in systematic conservation planning to meet global biodiversity goals. Trends in Ecology & Evolution 40: 395–410. 10.1016/j.tree.2024.12.002.

27. Gomes, C., R. Sousa, T. Mendes, R. Borges, P. Vilares, V. Vasconcelos, et al., 2016. Low genetic diversity and high invasion success of *Corbicula fluminea* (Bivalvia, Corbiculidae) (Müller, 1774) in Portugal. PLoS ONE 11: e0158108. 10.1371/journal.pone.0158108.

28. Hermoso, V., S. Linke, J. Prenda & H. P. Possingham, 2011a. Addressing longitudinal connectivity in the systematic conservation planning of fresh waters. Freshwater Biology 56: 57–70. 10.1111/j.1365-2427.2009.02390.x.

29. Hermoso, V., M. Clavero, F. Blanco-Garrido & J. Prenda, 2011b. Invasive species and habitat degradation in Iberian streams: an analysis of their role in freshwater fish diversity loss. Ecological Applications 21: 175–188. 10.1890/09-2011.1.

30. Hermoso, V., D. P. Ward & M. J. Kennard, 2012. Using water residency time to enhance spatio-temporal connectivity for conservation planning in seasonally dynamic freshwater ecosystems. Journal of Applied Ecology 49: 1028–1035. 10.1111/j.1365-2664.2012.02191.x.

31. Hermoso, V., A. F. Filipe, P. Segurado & P. Beja, 2015a. Effectiveness of a large reserve network in protecting freshwater biodiversity: a test for the Iberian Peninsula. Freshwater Biology 60: 698–710. 10.1111/fwb.12519.

32. Hermoso, V., A. F. Filipe, P. Segurado & P. Beja, 2015b. Filling gaps in a large reserve network to address freshwater conservation needs. Journal of Environmental Management 161: 358–365. 10.1016/j.jenvman.2015.07.023.

33. Ilhéu, M., P. Matono & J. M. Bernardo, 2014. Invasibility of Mediterranean-climate rivers by non-native fish: The importance of environmental drivers and human pressures. PLoS One 9: e109694. 10.1371/journal.pone.0109694.

34. IUCN, 2026. The IUCN Red List of Threatened Species. Version 2026–1. https://www.iucnredlist.org.

35. Knight, A. T., R. M. Cowling, M. Rouget, A. Balmford, A. T. Lombard & B. M. Campbell, 2008. Knowing but not doing: selecting priority conservation areas and the research–implementation gap. Conservation Biology 22: 610–617. 10.1111/j.1523-1739.2008.00914.x.

36. Kukkala, A. S. & A. Moilanen, 2013. Core concepts of spatial prioritisation in systematic conservation planning. Biological Reviews 88: 443–464. 10.1111/brv.12008.

37. Lehner, B. & G. Grill, 2013. Global river hydrography and network routing: baseline data and new approaches to study the world’s large river systems. Hydrological Processes 27: 2171–2186. 10.1002/hyp.9740.

38. Linke, S., R. L. Pressey, R. C. Bailey & R. H. Norris, 2007. Management options for river conservation planning: condition and conservation re-visited. Freshwater Biology 52: 918–938. 10.1111/j.1365-2427.2006.01690.x.

39. Linke, S., E. Turak & J. Nel, 2011. Freshwater conservation planning: the case for systematic approaches. Freshwater Biology 56: 6–20. 10.1111/j.1365-2427.2010.02456.x.

40. Linke, S., B. Lehner, C. Ouellet Dallaire, J. Ariwi, G. Grill, M. Anand, P. Beames, V. Burchard-Levine, S. Maxwell, H. Moidu, F. Tan & M. Thieme, 2019. Global hydro-environmental sub-basin and river reach characteristics at high spatial resolution. Scientific Data 6: 283. 10.1038/s41597-019-0300-6.

41. Liu, C., Newell, G., & White, M. (2016). On the selection of thresholds for predicting species occurrence with presence-only data. Ecology and evolution, 6(1), 337–348.

42. Lopes-Lima, M., R. Sousa, J. Geist, D. C. Aldridge, R. Araujo, J. Bergengren, et al., 2017. Conservation status of freshwater mussels in Europe: state of the art and future challenges. Biological Reviews 92: 572–607. 10.1111/brv.12244.

43. Lopes-Lima, M., L. E. Burlakova, A. Y. Karatayev, K. Mehler, M. Seddon & R. Sousa, 2018. Conservation of freshwater bivalves at the global scale: diversity, threats and research needs. Hydrobiologia 810: 1–14. 10.1007/s10750-017-3486-7.

44. Lopes-Lima, M., M. Hinzmann, S. Varandas, E. Froufe, J. Reis, C. Moreira, et al., 2020. Setting the stage for new ecological indicator species: a holistic case study on the Iberian dolphin freshwater mussel *Unio delphinus* Spengler, 1793. Ecological Indicators 111: 105987. 10.1016/j.ecolind.2019.105987.

45. Lopes-Lima, M., J. Reis, M. G. Alvarez, P. M. Anastácio, F. Banha, P. Beja, P. Castro, M. Gama, M. G. Gil, A. Gomes-dos-Santos, F. Miranda, J. G. Nogueira, R. Sousa, A. Teixeira, S. Varandas & E. Froufe, 2023. The silent extinction of freshwater mussels in Portugal. Biological Conservation 285: 110244. 10.1016/j.biocon.2023.110244.

46. Margules, C. R. & R. L. Pressey, 2000. Systematic conservation planning. Nature 405: 243–253. 10.1038/35012251.

47. Modesto, V., M. Ilarri, A. T. Souza, M. Lopes-Lima, K. Douda, M. Clavero & R. Sousa, 2018. Fish and mussels: importance of fish for freshwater mussel conservation. Fish and Fisheries 19: 244–259. 10.1111/faf.12252.

48. Nardelli, L., V. Fucilli, H. Pinto, J. N. Elston, A. Carignani, A. Petrontino, et al., 2024. Socio-economic impacts of the recent bio-invasion of *Callinectus sapidus* on small-scale artisanal fishing in southern Italy and Portugal. Frontiers in Marine Science 11: 1466132. 10.3389/fmars.2024.1466132.

49. Nogueira, J. G., A. Teixeira, S. Varandas, M. Lopes-Lima & R. Sousa, 2021a. Assessment of a terrestrial protected area for the conservation of freshwater biodiversity. Aquatic Conservation: Marine and Freshwater Ecosystems 31: 520–530. 10.1002/aqc.3502.

50. Nogueira, J. G., M. Lopes-Lima, S. Varandas, A. Teixeira & R. Sousa, 2021b. Effects of an extreme drought on the endangered pearl mussel *Margaritifera margaritifera*: a before/after assessment. Hydrobiologia 848: 3003–3013. 10.1007/s10750-019-04103-1.

51. Nogueira, J. G., R. Sousa, H. Benaissa, G. De Knijf, S. Ferreira, M. Ghamizi, D. V. Gonçalves, R. Lansdown, C. Numa, V. Prié, N. Riccardi, M. Seddon, M. Urbańska, A. Valentini, I. Vikhrev, S. Varandas, A. Teixeira & M. Lopes-Lima, 2021c. Alarming decline of freshwater trigger species in western Mediterranean key biodiversity areas. Conservation Biology 35: 1367–1379. 10.1111/cobi.13810.

52. Nogueira, J. G., M. Lopes-Lima, P. Beja, A. F. Filipe, E. Froufe, D. V. Gonçalves, J. P. Da Silva, R. Sousa, A. Teixeira, S. Varandas & V. Hermoso, 2023. Identifying freshwater priority areas for cross-taxa interactions. Science of the Total Environment 864: 161073. 10.1016/j.scitotenv.2022.161073.

53. Ordeix, M. & F. Casals, 2024. Why and when do freshwater fish migrate? Observations of migration patterns of the native fishes from the Iberian Peninsula (SW Europe). Limnetica 43: 9–28. 10.23818/limn.43.02.

54. Prié, V., A. Danet, A. Valentini, M. Lopes-Lima, P. Taberlet, A. Besnard, et al., 2023. Conservation assessment based on large-scale monitoring of eDNA: application to freshwater mussels. Biological Conservation 283: 110089. 10.1016/j.biocon.2023.110089.

55. Rato, A. S., C. M. Alexandre, S. Pedro, C. S. Mateus, E. Pereira, A. F. Belo, et al., 2024. New evidence of alternative migration patterns for two Mediterranean potamodromous species. Scientific Reports 14: 23910. 10.1038/s41598-024-74959-4.

56. Regulation (EU) 2024/1991, 2024. Regulation (EU) 2024/1991 of the European Parliament and of the Council of 24 June 2024 on nature restoration and amending Regulation (EU) 2022/869. Official Journal of the European Union L 2024/1991. https://eur-lex.europa.eu/eli/reg/2024/1991/oj.

57. Reis, J. & R. Araujo, 2009. Redescription of *Unio tumidiformis* Castro, 1885 (Bivalvia, Unionidae), an endemism from the south-western Iberian Peninsula. Journal of Natural History 43: 1929–1945. 10.1080/00222930902993724.

58. Sabater, S., A. Elosegi, M. J. Feio, R. Gómez, M. A. S. Graça, I. Muñoz, I. Pardo & A. M. Romaní, 2022. The Iberian rivers. In Tockner, K., C. Zarfl & C. T. Robinson (eds), Rivers of Europe, 2nd ed. Elsevier, Amsterdam: 181–224. 10.1016/B978-0-08-102612-0.00004-3.

59. Salgado-Rojas, J., E. Álvarez-Miranda, V. Hermoso, J. Garcia-Gonzalo & A. Weintraub, 2020. A mixed integer programming approach for multi-action planning for threat management. Ecological Modelling 418: 108901. 10.1016/j.ecolmodel.2019.108901.

60. Salgado-Rojas, J., I. Ceballos-Fuentealba, V. Hermoso, E. Álvarez-Miranda & J. Garcia-Gonzalo, 2023. *prioriactions*: multi-action conservation planning. R package. https://github.com/prioriactions/prioriactions. 10.32614/CRAN.package.prioriactions.

61. Salgado-Rojas, J., V. Hermoso & E. Álvarez-Miranda, 2025. *prioriactions*: multi-action management planning in R. Methods in Ecology and Evolution 16: 1028–1039. 10.1111/2041-210X.14220.

62. Sayer, C. A., E. Fernando, R. R. Jimenez, N. B. W. Macfarlane, G. Rapacciuolo, M. Böhm, et al., 2025. One-quarter of freshwater fauna threatened with extinction. Nature 638: 138–145. 10.1038/s41586-024-08375-z.

63. Schuster, R., J. O. Hanson, M. Strimas-Mackey & J. R. Bennett, 2020. Exact integer linear programming solvers outperform simulated annealing for solving conservation planning problems. PeerJ 8: e9258. 10.7717/peerj.9258.

64. Serra-Sogas, N., Kockel, A., Game, E. T., Grantham H., Possingham H.P., & McGowan, J. (2020). Marxan User Manual: For Marxan version 2.43 and above. The Nature Conservancy (TNC), Arlington, Virginia, United States and Pacific Marine Analysis and Research Association (PacMARA), Victoria, British Columbia, Canada.

65. Sousa, R., S. Varandas, R. Cortes, A. Teixeira, M. Lopes-Lima, J. Machado & L. Guilhermino, 2012. Massive die-offs of freshwater bivalves as resource pulses. Annales de Limnologie – International Journal of Limnology 48: 105–112. 10.1051/limn/2012003.

66. Sousa, R., A. Ferreira, F. Carvalho, M. Lopes-Lima, S. Varandas, A. Teixeira & B. Gallardo, 2020. Small hydropower plants as a threat to the endangered pearl mussel *Margaritifera margaritifera*. Science of the Total Environment 719: 137361. 10.1016/j.scitotenv.2020.137361.

67. Sousa, R., D. Halabowski, A. M. Labecka, K. Douda, O. Aksenova, Y. Bespalaya, et al., 2021. The role of anthropogenic habitats in freshwater mussel conservation. Global Change Biology 27: 2298–2314. 10.1111/gcb.15549.

68. Sousa, R., T. Zając, D. Halabowski, O. V. Aksenova, Y. V. Bespalaya, F. Carvalho, et al., 2023. A roadmap for the conservation of freshwater mussels in Europe. Conservation Biology 37: e13994. 10.1111/cobi.13994.

69. Vaughn, C. C. & C. M. Taylor, 1999. Impoundments and the decline of freshwater mussels: a case study of an extinction gradient. Conservation Biology 13: 912–920. 10.1046/j.1523-1739.1999.97343.x.

70. Wisz, M. S., J. Pottier, W. D. Kissling, L. Pellissier, J. Lenoir, C. F. Damgaard, et al., 2013. The role of biotic interactions in shaping distributions and realised assemblages of species: implications for species distribution modelling. Biological Reviews 88: 15–30. 10.1111/j.1469-185X.2012.00235.x.

71. Zając, T., D. C. Aldridge, M. Lopes-Lima, K. Zając, et al., 2026. An urgent call for the coordinated monitoring of European freshwater mussels. Conservation Letters 19: e70040. 10.1111/con4.70040.

